# Characterization of the Insulin Receptor in the Adult Zebrafish Kidney

**DOI:** 10.64898/2026.11.29.766157

**Authors:** Sherene Black, Iyinyeoluwa Okulate, Linda R. Johnson, Tracy D. Bell

**Affiliations:** Department of Natural Sciences, University of Maryland Eastern Shore, Princess Anne, MD 21853, USA

**Keywords:** Insulin receptor, *insra/insrb*, Mesonephros, Zebrafish, Proximal tubule, Akt phosphorylation, NHE3, Epithelial transport

## Abstract

Insulin regulates metabolic homeostasis and proximal tubule sodium reabsorption across vertebrates, yet the expression and spatial distribution of the insulin receptor in the mature adult teleost kidney have not been established. In this study, we investigated the baseline expression, spatial mRNA localization, and protein-level presence of the insulin receptor and downstream Akt signaling machinery in the adult zebrafish (*Danio rerio*) mesonephros. Reverse transcription-PCR across an adult tissue panel demonstrated native co-expression of duplicate insulin receptor paralogs (*insra* and *insrb*) in the kidney alongside apical sodium-hydrogen exchangers (*nhe3a, nhe3b*) and insulin-like growth factor-1 receptors (*igf-1ra, igf-1rb*). Whole-mount in situ hybridization (WISH) revealed specific spatial localization of *insr* transcripts within clusters of mesonephric tubules. At the protein level, immunoprecipitation and Western blot analyses confirmed expression of the teleost insulin receptor β-subunit in kidney lysates. Furthermore, detection of total and phosphorylated Akt confirmed the presence of active downstream signaling components within renal tissue. Together, these findings establish a baseline anatomical and biochemical characterization of duplicate insulin receptor paralogs and intact Akt signaling machinery in the adult zebrafish mesonephros, supporting its utility for investigating conserved endocrine control of renal epithelial transport.

## 1. INTRODUCTION

The metabolic functions of insulin are well established and primarily initiated through binding to the insulin receptor (IR), a transmembrane receptor tyrosine kinase belonging to the insulin/IGF receptor family (Lee & Pilch, 1994). The mature heterotetrameric receptor is composed of two extracellular α-subunits and two membrane-spanning β-subunits linked by disulfide bonds. Ligand binding triggers receptor autophosphorylation on specific tyrosine residues within the intracellular kinase domain of the β-subunit (Böni-Schnetzler et al., 1987; Avruch, 1998), recruiting downstream adaptor scaffolds including insulin receptor substrates (IRS-1/2). Phosphorylation of IRS proteins stimulates key intracellular signaling cascades, most notably the canonical phosphatidylinositol 3-kinase (PI3K) and Akt (protein kinase B) pathway (Boller et al., 2012; Boucher et al., 2014; Mackenzie & Elliott, 2014).

Beyond systemic glucose disposal and energy storage in classic metabolic target organs such as skeletal muscle, liver, and adipose tissue, insulin exerts direct physiological effects in the vertebrate kidney (Rabkin et al., 1984; Carnagarin et al., 2015). In mammalian kidneys, insulin receptors are distributed along distinct nephron segments, displaying a markedly higher density within the renal proximal tubule (PT) (Butlen et al., 1988). Direct perfusion and micropuncture studies have demonstrated that physiological concentrations of insulin stimulate proximal tubule volume and fluid reabsorption, decreasing urinary sodium excretion and modulating electrolyte balance (DeFronzo, 1981; Baum, 1987; Gesek & Schoolwerth, 1991). At the molecular level, insulin stimulates the apical sodium-hydrogen exchanger 3 (NHE3, SLC9A3) in proximal tubule epithelia in a concentration- and time-dependent manner (Klisic et al., 2002; Fuster et al., 2007). Mechanistic investigations have confirmed that this stimulatory action requires intact IRS-PI3K-Akt signaling: proximal tubules isolated from IRS-2 deficient mice exhibit significantly attenuated insulin-stimulated reabsorption (Zheng et al., 2005), and Akt2-dependent phosphorylation is required for apical trafficking and activation of NHE3 (Shiue et al., 2005).

The zebrafish (*Danio rerio*) is a well-established model organism for dissecting vertebrate organogenesis, epithelial transport physiology, and genetic disease mechanisms (Hsu et al., 2007; Howe et al., 2013). The zebrafish pronephros (the embryonic/larval kidney) and mesonephros (the mature adult kidney) possess nephrons with segmented structural and molecular homologies to mammalian nephrons, including neck segments, proximal convoluted and straight tubules, distal early and late tubules, and collecting ducts (Gerlach et al., 2011; McCampbell & Wingert, 2014). As a result of the teleost whole-genome duplication, zebrafish possess duplicated paralogs for numerous metabolic and transport genes, including two distinct insulin receptor genes (*insra* and *insrb*) and two apical sodium-hydrogen exchanger isoforms (*nhe3a* and *nhe3b*) (Howe et al., 2013).

Previous investigations have demonstrated that *insra* and *insrb* play vital, non-redundant roles during early teleost embryogenesis (Toyoshima et al., 2008). Western blotting using an anti-human IR-β antibody detected the ∼94 kDa receptor subunit in whole embryos (Toyoshima et al., 2008). However, the physiological presence, paralog expression profile, spatial localization, and biochemical detection of the insulin receptor in the *mature adult mesonephros* have not been established. Given the evolutionary conservation of insulin-mediated epithelial transport across vertebrates, we hypothesized that adult zebrafish renal tissue natively expresses both insulin receptor paralogs and harbors downstream Akt signaling machinery within nephron tubule epithelia.

To test this hypothesis, we evaluated the tissue-specific distribution of *insra* and *insrb* alongside apical sodium transporters (*nhe3a, nhe3b*) across adult zebrafish organs by RT-PCR, determined the spatial mRNA localization of *insr* transcripts within the adult mesonephros by whole-mount in situ hybridization (WISH), and verified protein-level expression of the teleost IR-β subunit and phosphorylated Akt (p-Akt Ser473) in adult kidney lysates by immunoprecipitation and Western blot analysis.

## 2. MATERIALS AND METHODS

### 2.1 Zebrafish Husbandry & Ethics

Adult wild-type zebrafish (*Danio rerio*, AB/Tuebingen background, >5 months of age) were housed in a dedicated recirculating aquatic colony facility at the University of Maryland Eastern Shore. Water parameters were continuously maintained at 28.5 ± 0.5°C, pH 7.2–7.6, and conductivity 500–700 µS/cm under a standard 14:10 h light/dark photoperiod. Fish were fed twice daily with a combination of commercially formulated dry flake diet and freshly hatched live *Artemia* nauplii. All animal husbandry, surgical procedures, and tissue collections were conducted in strict accordance with the National Institutes of Health *Guide for the Care and Use of Laboratory Animals* and approved by the Institutional Animal Care and Use Committee (IACUC) at the University of Maryland Eastern Shore.

### 2.2 Tissue Harvesting and Total RNA Isolation

Adult zebrafish were euthanized via immersion in buffered MS-222 (tricaine methanesulfonate, 0.02% w/v; Sigma-Aldrich) until opercular movement ceased, followed by decapitation. Whole organs—including kidney (mesonephros), heart, skeletal muscle, gill filaments, and dorsal skin—were dissected under a stereomicroscope, immediately flash-frozen in liquid nitrogen or placed in chilled TRIzol™ Reagent (Invitrogen, Carlsbad, CA, USA), and stored at -80°C. Total RNA was extracted using a combined organic and silica-column protocol. Briefly, tissues were homogenized in TRIzol using a motorized pestle and sonicated on ice. Chloroform was added (0.2 mL per 1 mL TRIzol), samples were vigorously vortexed, incubated for 3 min at room temperature, and centrifuged at 12,000 × g for 15 min at 4°C. The upper aqueous phase was carefully transferred to a spin cartridge from the PureLink™ RNA Mini Kit (Invitrogen), treated with on-column PureLink DNase I to eliminate residual genomic DNA, and washed according to the manufacturer’s instructions. Total RNA was eluted in nuclease-free water, quantified by spectrophotometry (NanoDrop 2000, Thermo Fisher Scientific), and evaluated for purity (*A*_260_/*A*_280_ ≥ 1.95).

### 2.3 First-Strand cDNA Synthesis & End-Point RT-PCR

First-strand complementary DNA (cDNA) was synthesized from 1.0 µg of normalized total RNA using the iScript™ cDNA Synthesis Kit (Bio-Rad Laboratories, Hercules, CA, USA) containing a blend of oligo(dT) and random hexamer primers in a 20 µL total reaction volume. Reverse transcription was performed on a thermal cycler under the following conditions: priming at 25°C for 5 min, reverse transcription at 46°C for 20 min, and enzyme inactivation at 95°C for 1 min. Working cDNA templates were diluted 1:5 in sterile nuclease-free water.

Gene-specific primer sets for *insra, insrb, nhe3a, nhe3b, igf-1ra, igf-1rb*, and beta-actin (*actb1*) were synthesized based on established published sequences (Table 1). End-point PCR amplifications were performed in 25 µL reaction mixtures containing 1× PCR buffer, 1.5 mM MgCl2, 0.2 mM dNTPs, 0.4 µM forward and reverse primers, 1.0 U Platinum™ Taq DNA Polymerase (Invitrogen), and 2.0 µL of diluted cDNA template. Thermal cycling parameters were: initial denaturation at 94°C for 3 min; followed by 35 cycles of denaturation at 94°C for 30 s, gene-specific primer annealing at 58–60°C for 30 s, and extension at 72°C for 45 s; with a final extension step at 72°C for 7 min. PCR amplicons were resolved by electrophoresis on 1.5% (w/v) agarose gels stained with ethidium bromide in 1× TAE buffer and visualized on a ChemiDoc™ Gel Imaging System (Bio-Rad). A 100 bp DNA ladder (New England Biolabs) was included on all gels to confirm amplicon sizes. Negative controls lacking reverse transcriptase (no-RT) and non-template water controls (NTC) were included in every run to verify absence of genomic DNA contamination.

**Table 1.**
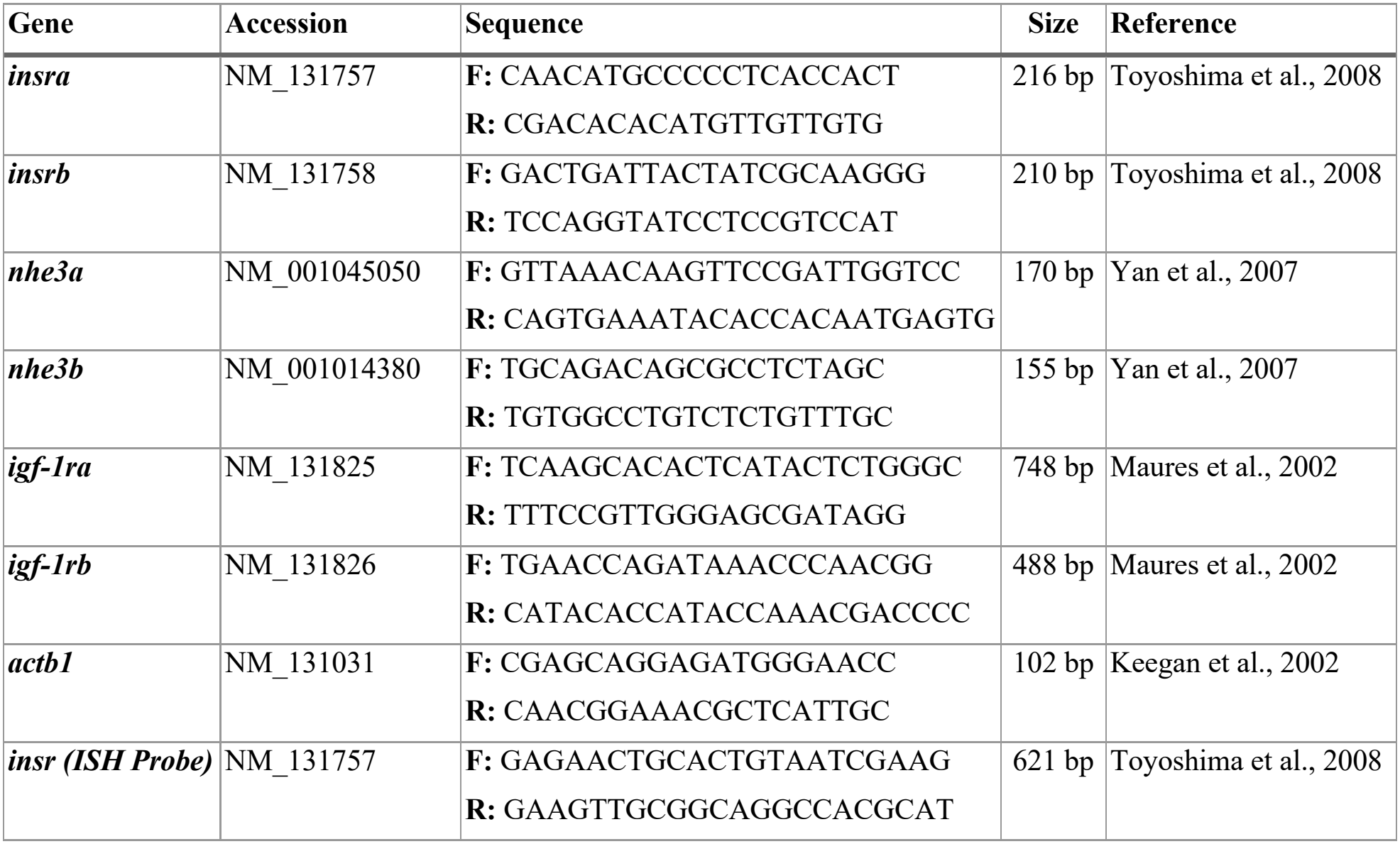
Oligonucleotide primers used for RT-PCR analysis and in situ hybridization riboprobe synthesis.

### 2.4 Whole-Mount In Situ Hybridization (WISH)

Spatial localization of insulin receptor mRNA transcripts was mapped in adult mesonephros using whole-mount in situ hybridization modified from protocols established by Thisse & Thisse (2008).

A 621-bp cDNA fragment targeting conserved coding sequences common to both *insra* and *insrb* (Toyoshima et al., 2008) was amplified by PCR using gene-specific primers (Forward: 5′-GAGAACTGCACTGTAATCGAAG-3′; Reverse: 5′-GAAGTTGCGGCAGGCCACGCAT-3′; Table 1). The purified amplicon was subcloned into the pGEM®-T Easy vector (Promega, Madison, WI, USA) and transformed into competent *Escherichia coli* JM109 cells. Plasmids were isolated and subjected to bidirectional Sanger DNA sequencing to confirm insert identity and orientation. Plasmids were linearized with SpeI restriction endonuclease. Digoxigenin (DIG)-labeled sense (negative control) and antisense (experimental) riboprobes were synthesized via in vitro transcription using T7 and SP6 RNA polymerases, respectively, in the presence of DIG-11-UTP labeling mix (Roche Applied Science, Indianapolis, IN, USA).

For tissue preparation, adult zebrafish were euthanized, ventral body cavities were opened, and fish were fixed in 4% paraformaldehyde (PFA) in 1× PBS containing 0.1% DMSO overnight at 4°C. The mesonephroi were microdissected, rinsed in PBS containing 0.1% Tween-20 (PBSTw), bleached in a solution of 3% hydrogen peroxide, 0.5% KOH, and 0.1% Tween-20 to clear pigmentation, and permeabilized with 10 µg/mL Proteinase K (Roche) in PBSTw for 25 min at room temperature. Tissues were post-fixed in 4% PFA for 20 min, rinsed, prehybridized in hybridization buffer (50% deionized formamide, 5× SSC, 50 µg/mL heparin, 500 µg/mL torula yeast RNA, 0.1% Tween-20, adjusted to pH 6.0 with citric acid) for 2 h at 65°C, and hybridized overnight at 65°C with approximately 200 ng/mL DIG-labeled sense or antisense riboprobes. Following stringent post-hybridization SSC washes at 65°C, tissues were blocked in 5% heat-inactivated goat serum in PBSTw for 2 h and incubated overnight at 4°C with an alkaline phosphatase (AP)-conjugated anti-digoxigenin Fab fragment antibody (1:10,000; Roche Diagnostics). Chromogenic color development was performed using nitroblue tetrazolium / 5-bromo-4-chloro-3-indolyl phosphate (NBT/BCIP; Roche) substrate in the dark. Reaction development was monitored under a stereomicroscope and terminated simultaneously in both sense and antisense tissues by extensive washes in PBSTw. Kidneys were progressively cleared through a glycerol series (30%, 50%, 70% in PBS) and mounted on glass slides. Digital brightfield images were acquired using a Cytation™ 5 Cell Imaging Multi-Mode Reader (BioTek Instruments, Winooski, VT, USA).

### 2.5 Tissue Homogenization & Immunoprecipitation (IP)

Due to the low individual mass of the adult teleost mesonephros (∼1 mg wet weight per kidney), kidney tissues were pooled from adult zebrafish cohorts (*N* = 10–15 fish per preparation) to generate sufficient protein for biochemical analysis. Tissues were homogenized on ice in modified RIPA lysis buffer (50 mM Tris-HCl pH 7.4, 150 mM NaCl, 1 mM EDTA, 1% Triton X-100, 0.5% sodium deoxycholate, 0.1% SDS, 10 mM sodium fluoride, 1 mM sodium orthovanadate, 20 mM sodium pyrophosphate) supplemented with complete protease inhibitor cocktail (Roche Applied Science) and Halt™ phosphatase inhibitor cocktail (Thermo Fisher Scientific). Homogenates were agitated for 30 min at 4°C and clarified by centrifugation at 12,000 × g for 30 min at 4°C. Supernatants were collected, and protein concentrations were determined by the bicinchoninic acid (BCA) assay (Pierce, Rockford, IL, USA) using bovine serum albumin (BSA) as a standard.

For immunoprecipitation of the insulin receptor, equal volumes of pooled kidney lysate (∼250– 500 µg total protein) were pre-cleared with Protein G PLUS-Agarose beads (Santa Cruz Biotechnology, Dallas, TX, USA; sc-2002) for 1 h at 4°C to minimize non-specific binding. Pre-cleared lysates were incubated with 2.0 µg of mouse monoclonal primary antibody directed against the human insulin receptor β-subunit (Santa Cruz Biotechnology; insulin Rβ clone CT-3) overnight with gentle rocking at 4°C. Immune complexes were captured by adding 30 µL of resuspended Protein G PLUS-Agarose bead slurry for 2 h at 4°C. Beads were pelleted by centrifugation at 2,500 × g for 30 s at 4°C and washed five times with ice-cold 1× PBS. Immunoprecipitated protein complexes were eluted by boiling in 30 µL of 2× reducing Laemmli sample buffer (120 mM Tris-HCl pH 6.8, 4% SDS, 20% glycerol, 10% 2-mercaptoethanol, 0.02% bromophenol blue) for 5 min, pelleted at 12,000 × g for 30 s, and the resulting supernatant was collected for SDS-PAGE.

### 2.6 Western Blot Analysis of IR-β, Akt, and Phospho-Akt

For direct Western blot analysis of tissue lysates, normalized total protein samples (50 µg protein/lane) or immunoprecipitated eluates were resolved by SDS-PAGE on 7.5% or 4–15% Mini-PROTEAN® TGX™ polyacrylamide gradient gels (Bio-Rad) and transferred onto 0.45 µm nitrocellulose membranes (Bio-Rad) at 100 V for 1 h at 4°C. Membranes were blocked in 5% (w/v) non-fat dry milk or 5% BSA in Tris-buffered saline containing 0.1% Tween-20 (TBST) for 2 h at room temperature. Membranes were probed overnight at 4°C with primary antibodies: anti-human IR-β (1:200; Santa Cruz Biotechnology; CT-3), anti-total Akt (1:1,000; Cell Signaling Technology, Danvers, MA, USA; no. 9272), anti-phospho-Akt Ser473 (1:1,000; Cell Signaling Technology; no. 9271), and anti-β-actin (1:1,000; Cell Signaling Technology; no. 4967) as an internal loading control.

Following five 5-min washes in TBST, membranes were incubated with horseradish peroxidase (HRP)-conjugated secondary antibodies: goat anti-mouse IgG-HRP (1:1,000 for IR-β; Cell Signaling Technology) or goat anti-rabbit IgG-HRP (1:2,000 for Akt, p-Akt, and β-actin; Cell Signaling Technology) for 2 h at room temperature. After five washes in TBST and a final rinse in TBS, immunoreactive protein bands were developed with SuperSignal™ West Pico PLUS Chemiluminescent Substrate (Thermo Fisher Scientific) according to the manufacturer’s protocol. Chemiluminescence signals were captured digitally using a ChemiDoc™ MP Gel Imaging System (Bio-Rad).

### 2.7 Image Acquisition & Densitometric Analysis

Densitometric analysis of Western blot bands was performed using ImageJ software (National Institutes of Health, Bethesda, MD, USA). Duplicate technical lanes were evaluated to ensure electrophoretic and transfer reproducibility across pooled tissue preparations. Band intensities were normalized against β-actin loading controls.

## 3. RESULTS

### 3.1 Tissue Distribution of Insulin Receptor Paralogs (*insra, insrb*)

To determine the tissue-specific distribution of insulin receptor transcripts in adult zebrafish, total RNA isolated from kidney (mesonephros), heart, skeletal muscle, gill filaments, and dorsal skin was evaluated by end-point RT-PCR (Fig. 1).

**Figure 1.**
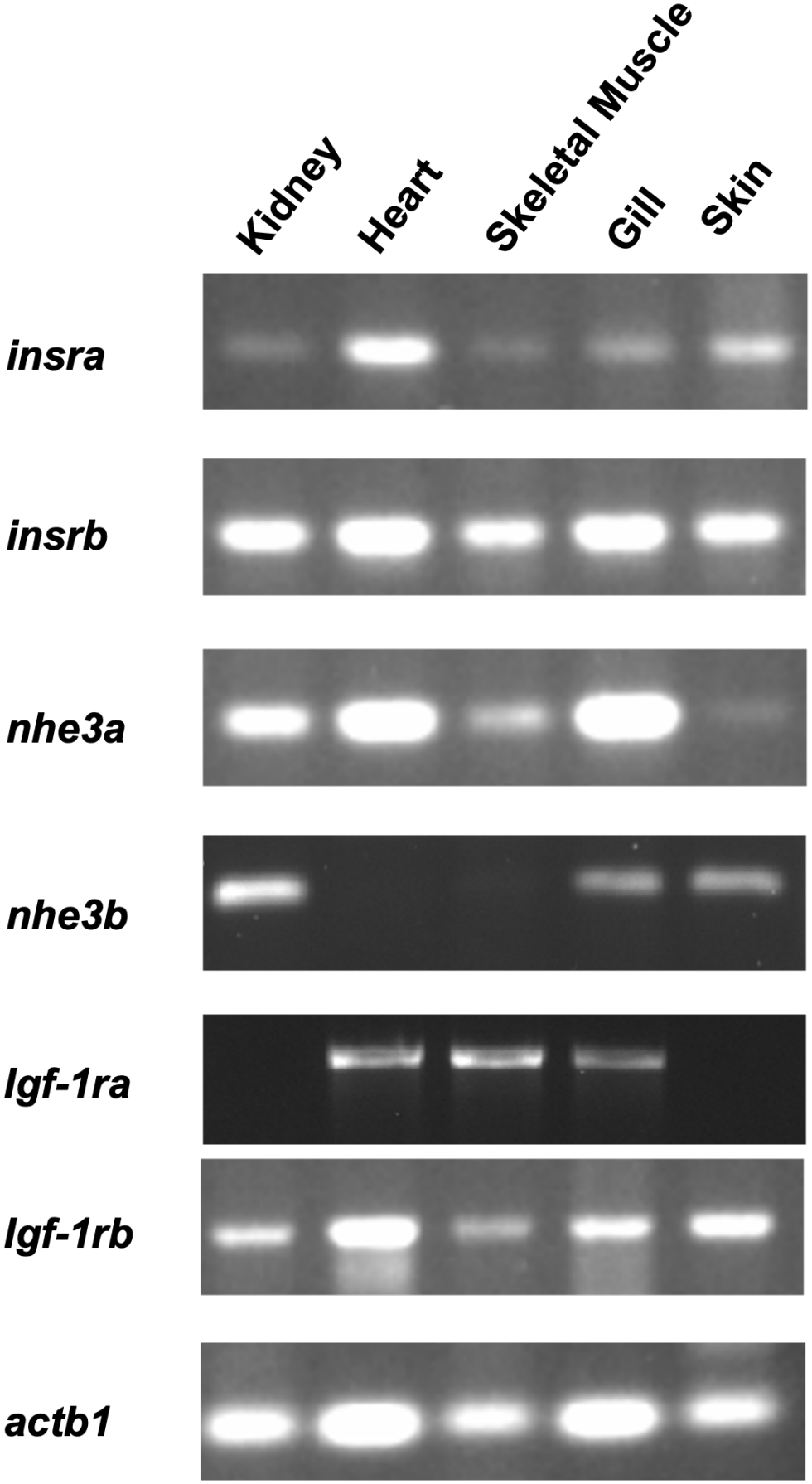
Gene expression and tissue distribution of insulin receptor paralogs (insra, insrb), apical sodium-hydrogen exchangers (nhe3a, nhe3b), and related receptors across adult zebrafish organs. Representative agarose gel electrophoresis of end-point RT-PCR amplicons resolved from adult zebrafish kidney (mesonephros), heart, skeletal muscle, gill filaments, and dorsal skin. Transcripts for both duplicate insulin receptor paralogs (*insra*, 216 bp; *insrb*, 210 bp) are co-expressed in the adult kidney. Downstream apical sodium exchangers (*nhe3a*, 170 bp; *nhe3b*, 155 bp) and insulin-like growth factor-1 receptors (*igf-1ra*, 748 bp; *igf-1rb*, 488 bp) are also detected in renal tissue. Beta-actin (*actb1*, 102 bp) served as the internal loading and template integrity control across all tissue preps. Molecular sizes were confirmed against a 100 bp DNA ladder.

Both duplicate insulin receptor paralogs, *insra* (216 bp) and *insrb* (210 bp), were readily amplified and co-expressed in adult kidney tissue (Fig. 1). In extra-renal tissues, *insra* transcripts were prominently detected in skeletal muscle and heart, with moderate expression in gills and skin. Conversely, *insrb* transcripts displayed a distinct distribution, showing robust expression in the kidney, gill, and muscle tissue, demonstrating paralog-specific expression profiles across adult organs.

Concurrently, we examined whether the kidney co-expresses the downstream epithelial transport targets and related receptor family members. Transcripts for both apical sodium-hydrogen exchanger isoforms, *nhe3a* (170 bp) and *nhe3b* (155 bp), were detected in adult kidney tissue, with *nhe3b* also detected in gill filaments, consistent with previous reports on ionocyte and renal sodium transport in teleosts (Yan et al., 2007). In addition, both insulin-like growth factor-1 receptor paralogs, *igf-1ra* (748 bp) and *igf-1rb* (488 bp), were co-expressed in kidney and non-renal tissues (Fig. 1). Amplification of beta-actin (*actb1*, 102 bp) demonstrated uniform template loading and RNA integrity across all tissue preparations.

### 3.2 Spatial mRNA Localization of the Insulin Receptor in Adult Kidney Tubules

To determine the spatial localization of the insulin receptor in the adult kidney, whole-mount in situ hybridization (WISH) was performed on intact adult kidneys using a 621-bp DIG-labeled riboprobe (Toyoshima et al., 2008) targeting conserved coding sequences common to both *insra* and *insrb* (Fig. 2, Table 1).

**Figure 2.**
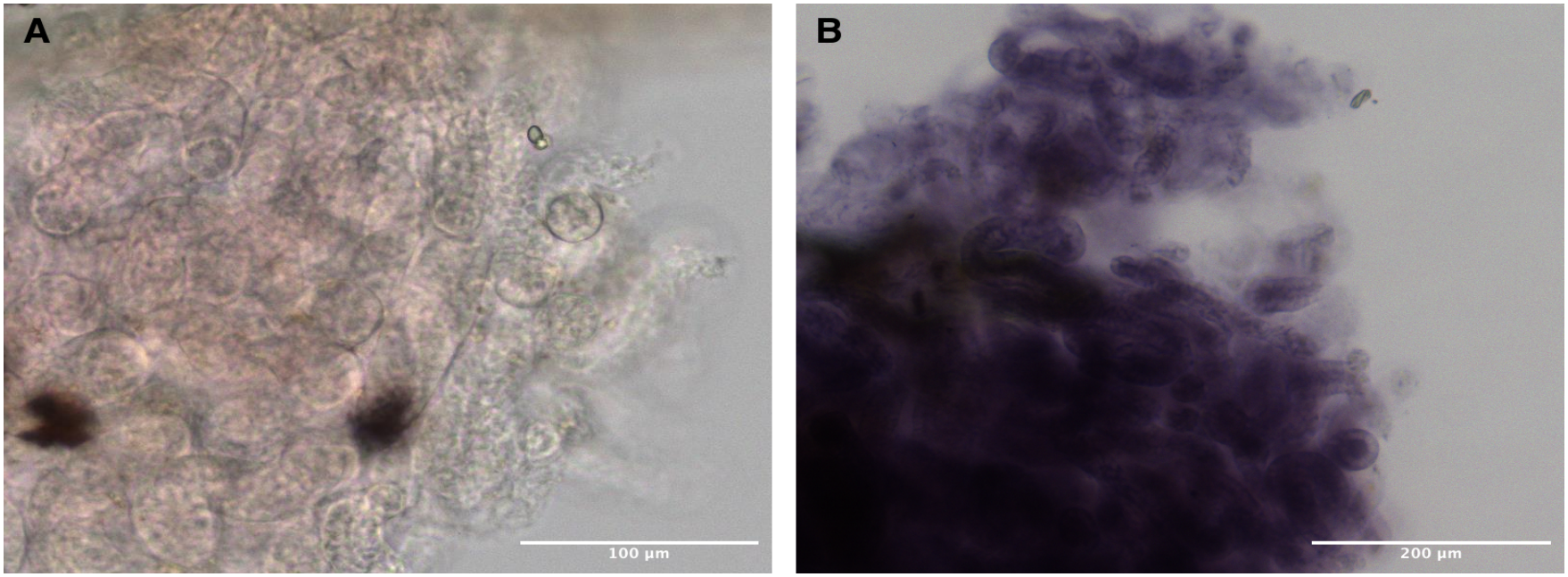
Spatial mRNA localization of insulin receptor transcripts within the adult zebrafish mesonephros. Whole-mount in situ hybridization (WISH) on intact adult mesonephroi using a 621-bp DIG-labeled riboprobe targeting conserved coding sequences of *insra* and *insrb*. **(A)** Sense probe control displays minimal non-specific background (20× magnification; scale bar = 100 µm). **(B)** Antisense probe reveals specific staining localized within clusters of mesonephric tubules (10× magnification; scale bar = 200 µm). Images are representative of 3 independent tissue preparations.

Kidney tissue incubated with the DIG-labeled sense control RNA probe displayed minimal non-specific background staining (Fig. 2A), establishing probe hybridization specificity. In sharp contrast, tissue hybridized with the DIG-labeled antisense RNA probe revealed robust, localized purple-blue staining (Fig. 2B). High-magnification brightfield imaging demonstrated that *insr* mRNA transcripts were localized specifically within clusters of mesonephric tubules, while surrounding non-tubular interstitial tissue exhibited minimal background staining. This spatial distribution confirms that insulin receptor expression is anatomically enriched within the renal tubules of the adult kidney.

### 3.3 Protein-Level Expression of IR-β and Downstream Akt Machinery in Kidney Lysates

To confirm that *insr* gene expression translates to mature protein within the adult kidney, immunoprecipitation and Western blot analyses were performed on pooled adult kidney lysates (Fig. 3).

**Figure 3.**
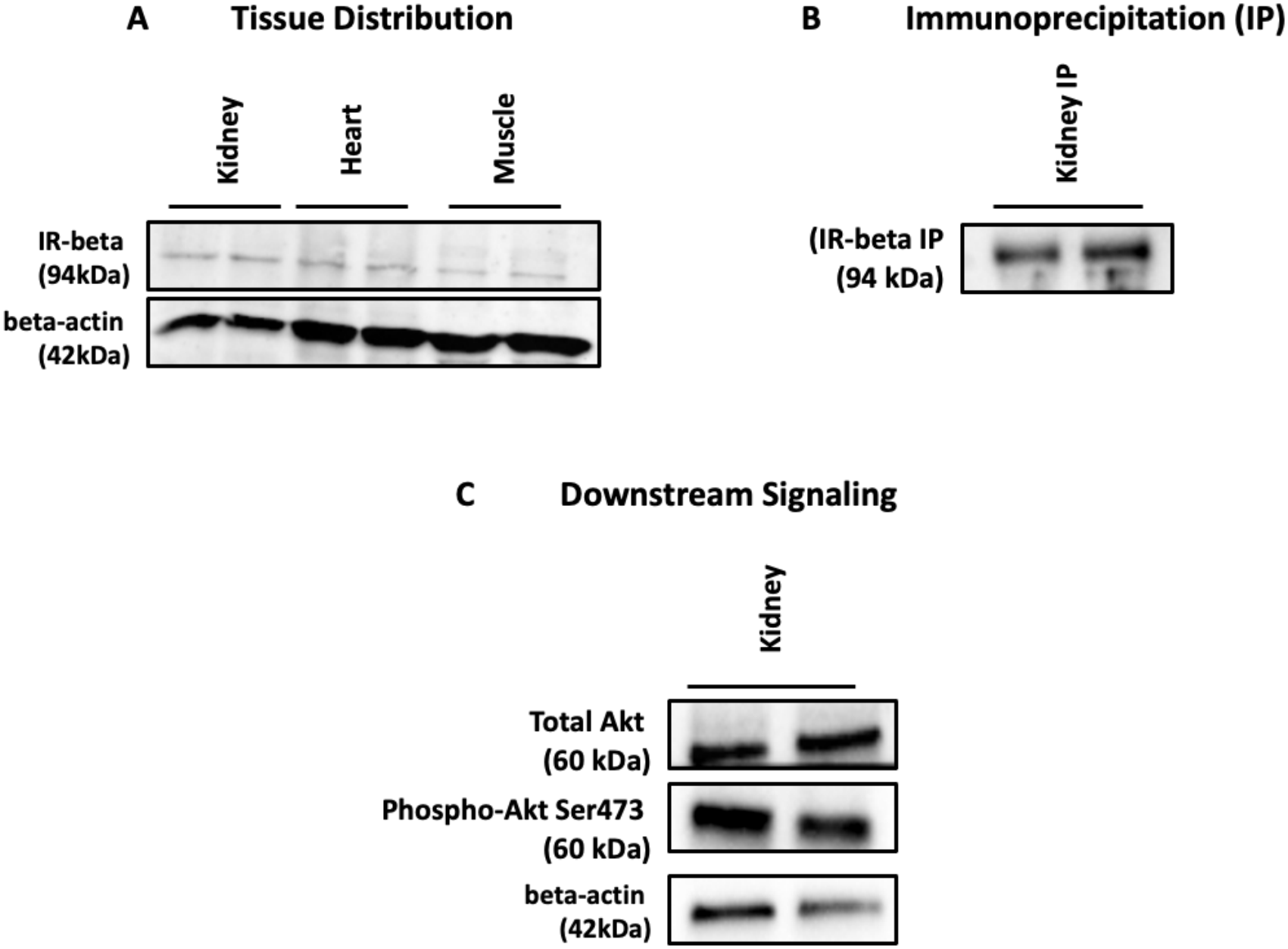
Protein-level detection of the insulin receptor β-subunit (IR-β), total Akt, and phosphorylated Akt (p-Akt Ser473) in adult zebrafish kidney lysates. Western blot and immunoprecipitation (IP) analyses of adult tissue lysates. **(A)** Direct Western blot demonstrating expression of the teleost IR-β subunit at ∼94 kDa across adult tissue lysates (Kidney, Heart, Skeletal Muscle; 50 µg protein/lane), with β-actin (42 kDa) as loading control. **(B)** Immunoprecipitation of IR-β from pooled adult kidney lysates (N = 10–15 fish per preparation) using mouse anti-human IR-β (CT-3) coupled to Protein G PLUS-agarose beads. A single robust immunoreactive band is resolved at ∼94 kDa across technical duplicate lanes, confirming antibody capture and molecular size. **(C)** Western blot detection of total Akt (∼60 kDa), constitutively active phosphorylated Akt (p-Akt Ser473, ∼60 kDa), and β-actin (42 kDa) in adult kidney lysates (50 µg protein/lane) across technical duplicate lanes. Chemiluminescence signals were captured digitally on a ChemiDoc™ MP Gel Imaging System.

Direct Western blotting across adult tissue extracts (kidney, heart, and skeletal muscle) using a monoclonal antibody directed against the human IR-β subunit (CT-3) identified a distinct protein band migrating at ∼94 kDa (Fig. 3A), matching the known molecular mass of the teleost IR-β subunit (Toyoshima et al., 2008). To definitively isolate and confirm receptor protein in renal tissue, immunoprecipitation (IP) was conducted using Protein G PLUS-agarose beads coupled with anti-IR-β. Immunoprecipitation successfully concentrated a robust immunoreactive band at ∼94 kDa in adult kidney lysates (Fig. 3B). This molecular weight corresponds to the expected size of teleost IR-β and is distinct from the higher molecular weight teleost IGF-1R-β subunit (∼105 kDa; Maures et al., 2002; Toyoshima et al., 2008), verifying that the antibody specifically captured the renal insulin receptor. Duplicate technical lanes demonstrated consistent electrophoretic migration and band density.

To determine whether adult kidney tissue expresses downstream signaling intermediates capable of transducing insulin receptor activation, kidney lysates were immunoblotted for total Akt and phosphorylated Akt (Ser473) (Fig. 3C). Western blot analysis demonstrated clear expression of total Akt migrating at ∼60 kDa. Furthermore, probing with a phosphospecific antibody revealed active, phosphorylated Akt (p-Akt Ser473) at the identical ∼60 kDa position in untreated adult kidney tissue, with β-actin (42 kDa) confirming equal sample loading across duplicate lanes (Fig. 3C). Detection of constitutively phosphorylated Akt establishes that the canonical PI3K/Akt signaling cascade is biochemically active and intact within the baseline physiological state of the adult zebrafish mesonephros.

## 4. DISCUSSION

Insulin plays a major role in homeostatic regulation which involves signal transduction through the insulin receptor (IR). Our findings demonstrate the expression of duplicate insulin receptor genes, *insra* and *insrb*, alongside apical sodium-hydrogen exchangers (*nhe3a, nhe3b*) and related *igf-1r* family members in the adult zebrafish kidney (Fig. 1). Furthermore, whole-mount in situ hybridization revealed that *insr* mRNA transcripts are spatially localized within mesonephric nephron tubule clusters (Fig. 2), consistent with the distribution of proximal tubules which serve as the primary site of renal solute reabsorption. At the protein level, immunoprecipitation and Western blot analysis confirmed the presence of the teleost IR-β subunit at ∼94 kDa (Fig. 3), consistent with the molecular weight previously reported in zebrafish embryos by Toyoshima et al. (2008).

In mammalian kidneys, previous studies have revealed that the stimulatory effect of insulin on NHE3 and proximal tubule Na+ transport is mediated, in part, through the IRS–PI3K–Akt pathway (Klisic et al., 2002; Zheng et al., 2005). Moreover, Akt has been shown to be critical for PI3K-mediated phosphorylation and apical trafficking of NHE3 in proximal tubule cells (Shiue et al., 2005). Here, we detected baseline protein expression of total Akt as well as phosphorylated Akt (p-Akt Ser473) in adult kidney lysates (Fig. 3), demonstrating that the downstream kinase machinery linked to NHE3 transport regulation is present and active in the adult zebrafish mesonephros.

Together, these findings indicate that the renal insulin receptor signaling axis is fundamentally conserved across vertebrates, with essential roles in body fluid and osmotic homeostasis. Establishing this conserved axis in the zebrafish mesonephros provides an effective non-mammalian model to investigate the role of renal insulin signaling in metabolic homeostasis, proximal tubule Na^+^ transport, and the clinical link between hyperinsulinemia and hypertension.

While this study establishes a baseline molecular and anatomical map of the renal insulin receptor in adult zebrafish, several questions remain. First, because our riboprobe targeted a conserved sequence common to both *insra* and *insrb*, additional experiments using specific probes for the two individual isoforms will be necessary to determine distinct expression patterns along specific nephron segments. Second, future functional experiments will be necessary to investigate the specific transport events regulated by IR signaling and to evaluate the mechanisms underlying the antinatriuretic effect of insulin on NHE3 regulation in the zebrafish kidney.

## FUNDING AND ACKNOWLEDGMENTS

### Funding

This work was supported by the National Science Foundation (NSF) Historically Black Colleges and Universities Undergraduate Program (HBCU-UP) Research Initiation Award (RIA) Grant No. 1800781 to T.D.B., alongside research infrastructure support from the Department of Natural Sciences at the University of Maryland Eastern Shore.

## Acknowledgments

The authors thank the Department of Natural Sciences at the University of Maryland Eastern Shore for providing laboratory facilities and institutional support for graduate and undergraduate research. The authors also thank Dr. Bruce Draper (University of California, Davis) for training and technical guidance in zebrafish *in situ* hybridization protocols.

